# A suite of genetically encoded bidirectional manipulators of S-adenosylmethionine

**DOI:** 10.64898/2026.12.11.773416

**Authors:** Teagan S. Dean, Sarah Bi, Sining Wang, Arnav Jhawar, Katarina A. Cohen, Megan Chen, Edmund Kapelczak, Michael J. Sun, Alexia Andrikopoulous, Danielle L. Schmitt, Tara TeSlaa

## Abstract

S-adenosylmethionine (SAM), is the universal methyl donor across all domains of life. SAM, synthesized in the methionine cycle, methylates a wide range of biomolecules to regulate diverse cellular processes, including gene expression, redox homeostasis, and cell fate decisions. Alterations in the levels of SAM have been linked to changes in stem cell pluripotency, organismal lifespan, and liver health. Despite the known role of SAM in metabolism, few tools exist that can mechanistically dissect the role of SAM in influencing cell function. To address this knowledge gap, we report the development of two novel genetically encoded tools, SAMulator and SAMeater, that enable precise bidirectional manipulation of SAM levels. We identified two SAMulators that increase intracellular SAM levels by more than 50-fold and 20-fold relative to control, and two SAMeaters that decrease intracellular SAM levels by more than 10-fold and by approximately half relative to control. In mammalian cells, we find that SAM manipulation precisely influences methionine cycle flux. We find limited impact on global readouts of methylation, but instead find SAM concentration-dependent changes in RNA abundance. Together, these findings establish SAMulator and SAMeater as effective tools for precise, intracellular SAM manipulation, enabling direct mechanistic investigation of how SAM levels influence cell function.^1^

## Introduction

S-adenosylmethionine (SAM) functions as the universal methyl group donor, being used by methyltransferases to methylate nucleic acids, proteins, lipids, and metabolites^1^. SAM is produced through the adenylation of methionine by methionine adenosyl transferases (MATs), of which there are two isoforms in mammals, MAT1A and MAT2A, which have tissue-specific expression and regulation^2^. In addition to methylation, SAM is an intermediate in the methionine cycle, providing precursors for polyamine synthesis and the transsulfuration pathway. Thus, SAM is an essential metabolite used to catalyze methylation reactions and manage redox homeostasis, amongst other roles.

Given the important role of SAM in cell function, there has been significant interest in studying SAM metabolism and the impact of perturbing SAM on physiology. For instance, studies providing supplemental SAM to mice rescued muscle stem cell aging^3^. Others have found that knocking out either SAM producing or SAM consuming enzymes in mice resulted in liver steatosis^2,4,5^. Studies using methionine restriction have found depleted SAM levels, which correlated with extended lifespan in model organisms^6^. However, all of these studies generally use either supplementation or deprivation of methionine or SAM that can have off-target effects or multiple effects that are difficult to interpret. In addition, there are no known plasma membrane transporters for SAM, so directly attributing changes to exogenous SAM could be difficult^7^. Additionally, methionine restriction can impact much more than SAM levels in cells and organisms. Thus, tools that can precisely manipulate SAM levels without off-target effects would allow for more detailed mechanistic studies into the impact of SAM on physiology.

Genetically encoded manipulators of metabolism (GEMMs) are tools that leverage enzymes to selectively modulate a single metabolite or metabolite ratio^8^. GEMMs have been developed to modulate NADH/NAD+, NADPH/NADP+, mitochondrial membrane potential, and CoQH2/CoQ, amongst other biochemical species and functions^9–12^. With these tools, precise mechanisms behind metabolic regulation can be determined using a “scalpel-like” approach, rather than a “sledgehammer.” Thus, GEMMs for SAM would enable precise manipulation of SAM, resulting in the ability to elucidate the role of SAM in cell function.

Recently, a “methyl sink” was reported that uses eugenol O-methyltransferase from *Ocimum basiliaum* to decrease SAM levels through the methylation of exogenous eugenol^13^. While this tool can deplete SAM, the reliance of this manipulator on the presence of eugenol requires supplementation. Additionally, this tool does not enable the increase of intracellular SAM, leaving an incomplete toolbox for SAM manipulation.

In this work, we introduce a bidirectional, complimentary arsenal of GEMMs to manipulate SAM levels. We first develop SAMulator, a set of GEMMs that increases SAM in cells without significantly perturbing other pathways. We then develop SAMeater, a set of GEMMs that decrease SAM levels. For both SAMulator and SAMeater, we have two variants, one with a modest impact on SAM levels and another with a strong impact on SAM levels, resulting in a tunable toolbox of SAM manipulators. We then bidirectionally manipulate SAM, determining how SAM manipulation influences gene expression and cell proliferation. Altogether, we establish SAMulator and SAMeater, a novel toolset for bidirectional SAM manipulation.

## Results

### Development of SAMulator to increase intracellular SAM levels

To develop a GEMM that would increase SAM in cells, we explored various MATs, as this is the only known enzyme capable of synthesizing SAM from methionine and ATP. We considered six MAT homologs derived from various species across domains of life (Fig. 1a)^14^. These candidates were selected based on their reported catalytic turnover rates (k_cat_) to evaluate their potential to increase SAM synthesis in mammalian cells (Supplementary Fig. 1a)^15–19^. To assess candidate expression, we generated human codon optimized constructs encoding each MAT homolog fused to the fluorescent protein mScarlet and an Xpress epitope tag, then expressed these constructs in HeLa cells (Fig. 1b). Four of the six candidates expressed in HeLa cells, two of which are mammalian derived (M. *musculus* and H. *sapiens*) and two of which are protozoan or archaea derived (P. *falciparum* and M. *jannaschii*, respectively) (Supplementary Fig. 1b). To evaluate the enzymatic activity of these MAT candidates, we measured SAM, SAH, methionine, and ATP using liquid chromatography-mass spectrometry (LC-MS). All four candidates increased SAM levels to different magnitudes, while SAH, methionine, and ATP levels remained largely unchanged (Supplementary Fig. 1c-f). M. *musculus* MAT (Mm MAT) and P. *falciparum* (Pf MAT) produced the greatest increases in SAM levels among the mammalian and non-mammalian candidates, respectively. Therefore, we selected these candidates, referred to as SAMulator-H (high; Mm MAT) and SAMulator-L (low; Pf MAT), for subsequent studies to investigate how varying degrees of SAM elevation influence downstream cellular functions.

**Figure 1.**
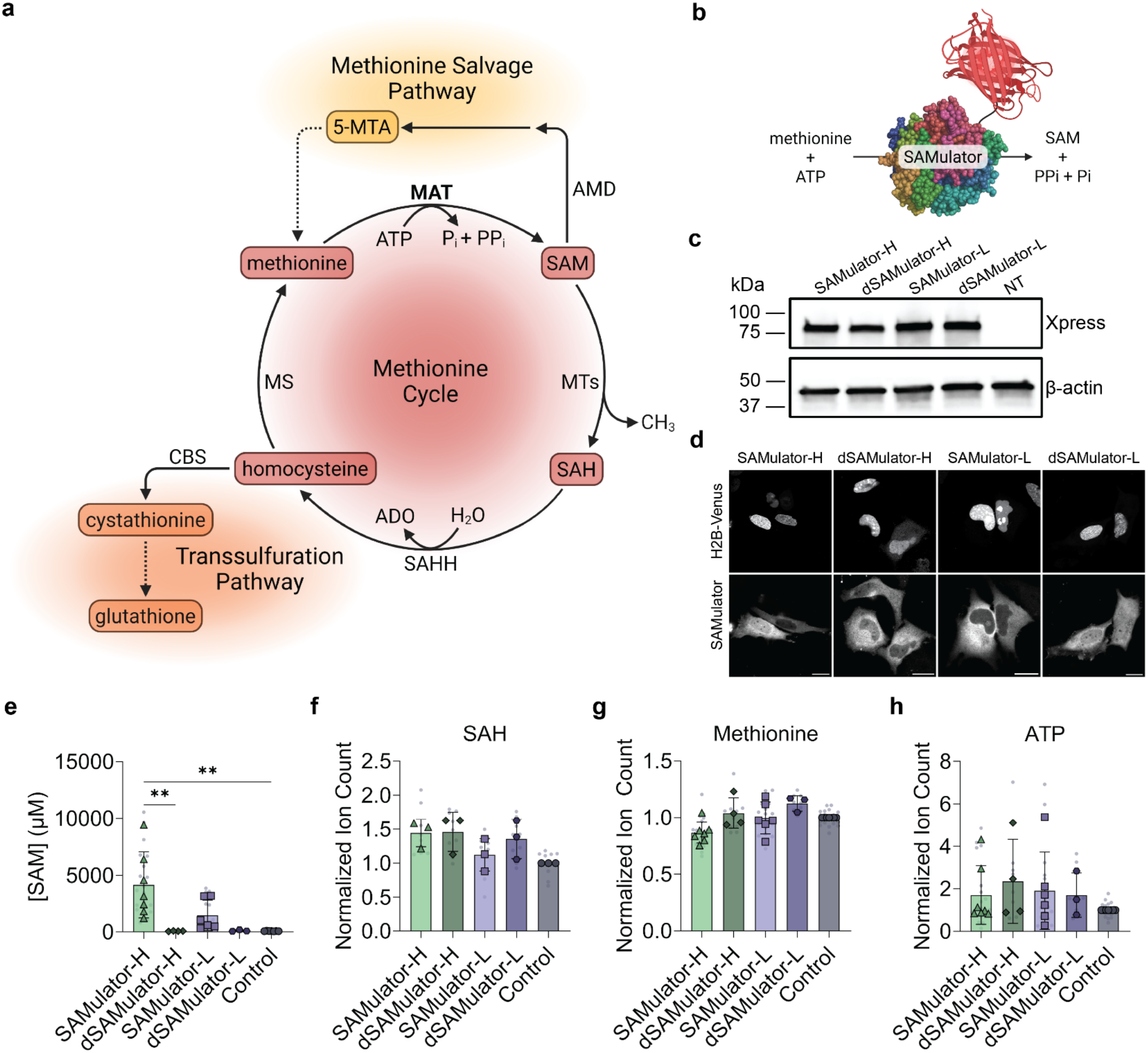
Development of SAMulator to increase intracellular SAM levels. a. Diagram of the methionine cycle and connections to the methionine salvage pathway and transsulfuration pathway. 5-MTA, 5-methylthioadenosine; MAT, methionine adenosyltransferase; ATP, adenosine triphosphate; P_i_, inorganic phosphate; PP_i_, inorganic pyrophosphate; AMD, S-adenosylmethionine decarboxylase 1; SAM, S-adenosylmethionine; MTs, methyltransferases; SAH, S-adenosylhomocysteine; ADO, adenosine; SAHH, S-adenosylhomocysteine hydrolase; CBS, cystathionine beta synthase; MS, methionine synthase. Created in BioRender. Dean, T. (2026). b. Schematic of SAMulator showing the Alphafold3 predicted structure of MAT fused to the fluorescent protein mScarlet. MAT catalyzes the synthesis of SAM from methionine and ATP, producing P_i_ and PP_i_. Created in BioRender. Dean, T. (2026). c. Western blot of Xpress-fused SAMulator expression in HeLa cells, as well as non-transfected (NT) control cells. Representative images from one of three independent experiments. d. Representative images of HeLa cells co-expressing SAMulators and H2B-Venus. Scale bar represents 20 μm. e. Quantification of SAM levels by LC-MS (n=3-7 independent experiments with 3 technical replicates). **P<0.01; ordinary one-way ANOVA with Tukey’s multiple comparisons test. f-h. Normalized ion count for (f) SAH, (g) methionine, and (h) ATP measured by LC-MS (n=3-7 independent experiments with 3 technical replicates). Ion counts were normalized to the average ion count of Control. For all graphs, technical replicates are shown in small, gray circles, and the average of each independent experiment is shown in a colored symbol. P values > 0.05 are not shown. Control: mClover-mRuby expressing cells.

To establish appropriate experimental controls, we generated catalytically inactive variants by introducing R265H and R260H substitutions in SAMulator-H and SAMulator-L, respectively^20^. These variants, collectively referred to as dSAMulator, serve as negative controls. All SAMulator constructs expressed in HeLa cells (Fig. 1c). Fluorescence microscopy also revealed that SAMulator and dSAMulator are predominantly localized in the cytosol and largely excluded from the nucleus (Fig. 1d). To validate the dSAMulator variants as effective negative controls, we measured SAM, SAH, methionine, and ATP in HeLa cells using LC-MS. Both dSAMulator variants did not significantly alter SAM levels relative to an mClover-mRuby control, whereas SAMulator-H and SAMulator-L increased SAM levels by more than 50-fold and 20-fold, respectively (Fig. 1e). In contrast, SAH, methionine, and ATP levels remained largely unchanged across all conditions relative to the control (Fig. 1f-h).

To demonstrate the use of SAMulator and dSAMulator in multiple contexts, we expressed SAMulator and dSAMulator in other cell lines, including Hepa 1-6 and 3T3-L1 cells (Supplementary Fig. 1g and 1l). Both SAMulator constructs elevate SAM levels, although SAMulator-H retains its robust capability of increasing SAM levels while SAMulator-L activity is slightly diminished in these cell lines (Supplementary Fig. 1h and 1m). Similar to HeLa cells, SAH, methionine, and ATP remain largely unchanged in both Hepa 1-6 and 3T3-L1 cells (Supplementary Fig. 1i-k and 1n-p).

### SAMulator increases methionine cycle flux

To further characterize the metabolic effects of SAMulator expression, we performed targeted metabolomics using HeLa cells expressing SAMulator or dSAMulator. Both SAMulators exhibited similar metabolic profiles, characterized by reduced abundance of various metabolites (Supplementary Fig. 2a). In addition to elevating SAM levels, both SAMulator constructs also increased cystathionine and 5’-methylthioadenosine (5-MTA) which scaled with the magnitude of SAM elevation (Fig. 2a and 2b).

**Figure 2.**
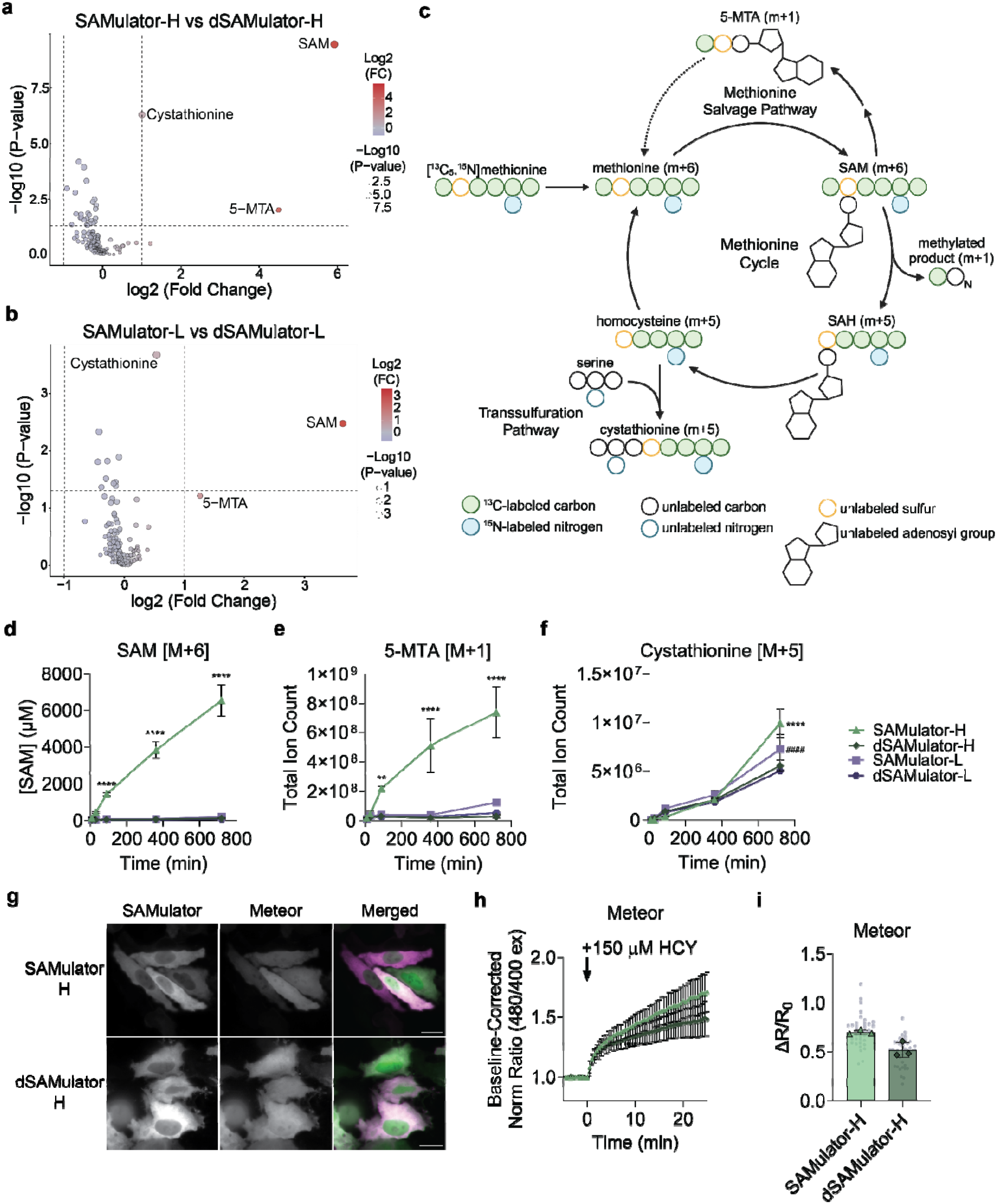
SAMulator increases methionine cycle flux. a-b. Targeted metabolomics volcano plot comparing HeLa cells expressing (a) SAMulator-H versus dSAMulator-H and (b) SAMulator-L versus dSAMulator-L. Dots are colored based on their Log_2_ fold change (FC) value. Each dot represents a metabolite that is colored by log_2_FC (red=increased abundance, blue=decreased abundance) and sized by -log_10_P value. Dashed lines indicate significance thresholds of |log_2_FC > 1| and P<0.05. c. Diagram of [^13^C_5_,^15^N]methionine tracer incorporation into the methionine cycle, methionine salvage pathway, and transsulfuration pathway. Labeled carbons and nitrogens are colored green and blue, respectively. Unlabeled carbons, nitrogens, and sulfurs are outlined in black, blue and yellow, respectively. d. Total ion count of [M+6] SAM labeling in HeLa cells expressing SAMulators and dSAMulators. ****P<0.0001; two-way ANOVA with Šídák’s multiple comparisons test. Representative data from one of two independent experiments. e-f. Total ion count of (e) [M+1] 5-MTA and (f) [M+4] cystathionine labeling in HeLa cells expressing SAMulators and dSAMulators. **P<0.01, ****P<0.0001, ^####^P<0.0001; two-way ANOVA with Tukey’s multiple comparisons test. Representative data from one of two independent experiments. g. Representative images of HeLa cells co-expressing Meteor with either SAMulators or dSAMulators. Scale bar represents 20 μm. h. Normalized response of untargeted Meteor to 150μM homocysteine addition in HeLa cells expressing SAMulator-H and dSAMulator-H (n=3 independent experiments). i. Maximum ratio change of Meteor in response to 150μM homocysteine addition in HeLa cells expressing SAMulator-H and dSAMulator-H (n=3 independent experiments with n=38 cells for SAMulator-H, n=42 cells for dSAMulator-H). For graph (i) individual cells are shown in small, gray circles, and the average of each independent experiment is shown in a colored symbol. P values > 0.05 are not shown.

Cystathionine and 5-MTA are metabolites associated with the transsulfuration and methionine salvage pathways, respectively, suggesting that SAM elevation is accompanied by changes in metabolic pathways connected to the methionine cycle (Fig. 1a). Increased cystathionine levels may result from SAM-dependent allosteric activation of cystathionine β-synthase (CBS), whereas increased 5-MTA levels may reflect changes in methionine salvage.

We next asked whether we could observe real-time changes in methionine cycle flux and downstream pathway flux by performing kinetic stable-isotope tracing with [U-^13^C_5_,^15^N]methionine (Fig. 2c). Tracer was added to HeLa cells expressing SAMulator or dSAMulator and labeling of the intracellular methionine pool remained relatively stable throughout the time course (Supplementary Fig. 2b and 2c). SAMulator-H exhibited rapid production of m+6 SAM, while SAMulator-L m+6 SAM production was moderately increased over dSAMulator-L (Fig. 2d). We calculated the SAM synthesis rate based on the slope of m+6 SAM production at pre-steady state time points within the linear range. SAMulator-H exhibited a synthesis rate of 1859 ± 569.9 pmol/(µL packed cells **·** min), compared to dSAMulator-H with 89.71 ± 67.87 pmol/(µL packed cells **·** min).

SAMulator-L exhibited a synthesis rate of 286.1 ± 247.5 pmol/(µL packed cells **·** min), compared to dSAMulator-L with 95.47 ± 57.46 pmol/(µL packed cells **·** min). We also found a striking induction 5-MTA production with SAMulator-H and a more moderate increase with SAMulator-L, indicating difference in the scale of increased methionine salvage flux with the two SAMulators. We also observed an increase in the rate of cystathionine labeling over the course of twelve hours indicating increased transsulfuration flux consistent with allosteric activation of CBS by SAM (Fig. 2e and 2f).

To measure the real-time dynamics of methionine in single cells expressing SAMulator, we deployed Meteor, a genetically encoded single-fluorophore biosensor for methionine we recently developed^21^. Meteor and SAMulator or dSAMulator were co-expressed in HeLa cells and after a 2-hour methionine starvation treated with the methionine precursor homocysteine (HCY), which can be methylated by methionine synthase (MS) to reform methionine (Fig. 2g). Thus, the response to HCY can serve as an indication of methionine cycle remethylation flux. HCY supplementation in SAMulator-expressing cells resulted in increased accumulation of methionine in comparison to dSAMulator-expressing cells (SAMulator-H ΔR/R0 = 0.709 ± 0.162, dSAMulator-H ΔR/R0 = 0.499 ± 0.137; Fig. 2h-i) reflecting increased flux through the methionine cycle and increased capacity for methionine production through remethylation.

### Development of SAMeater to decrease intracellular SAM levels

To compliment SAMulator, we next sought to develop GEMMs to decrease SAM levels in cells. We identified SAM-consuming enzymes from various species and selected five candidates to screen for their ability to decrease intracellular SAM levels in mammalian cells (Supplementary Fig. 3a)^22–24^. To assess candidate expression, we generated human codon optimized constructs encoding each SAM-consuming enzyme fused to the fluorescent protein EGFP and an Xpress epitope tag, then expressed candidate SAMeaters in HeLa cells. Expression levels varied among the five candidates, with P. *horikoshii* and T. *fusca* SAM hydrolases (SH) having robust expression and the other three candidates exhibiting modest expression levels (Supplementary Fig. 3b). To evaluate the enzymatic activity of the five candidates, we used LC-MS to measure SAM and other metabolites involved in the respective reaction mechanisms. Mouse glycine N-methyltransferase (Mm GNMT) and bacteriophage T3 SAM lyase (T3 SL) effectively decreased intracellular SAM levels relative to control, whereas the remaining three candidates had minimal change in SAM levels (Supplementary Fig. 3c). Mm GNMT consumes SAM by methylating glycine to produce SAH and sarcosine (Fig. 3a). Consistent with this reaction, SAH and sarcosine levels increased significantly, while glycine levels remained unchanged (Supplementary Fig. 3d-f). T3 SL directly cleaves SAM into 5-MTA and homoserine lactone (Fig. 3b). Accordingly, 5-MTA levels increased significantly (Supplementary Fig. 3g). Both P. *horikoshii* SAM hydrolase (Ph SH) and T. *fusca* SAM hydrolase (Tf SH) hydrolyze SAM into methionine and adenosine. Although Tf SH significantly increased adenosine levels, SAM and methionine remained unchanged (Supplementary Fig. 3c, h-i). We selected Mm GNMT and T3 SL, referred to as SAMeater-L and SAMeater-H, respectively, for subsequent studies to investigate how varying degrees of SAM depletion influence downstream cellular functions.

**Figure 3.**
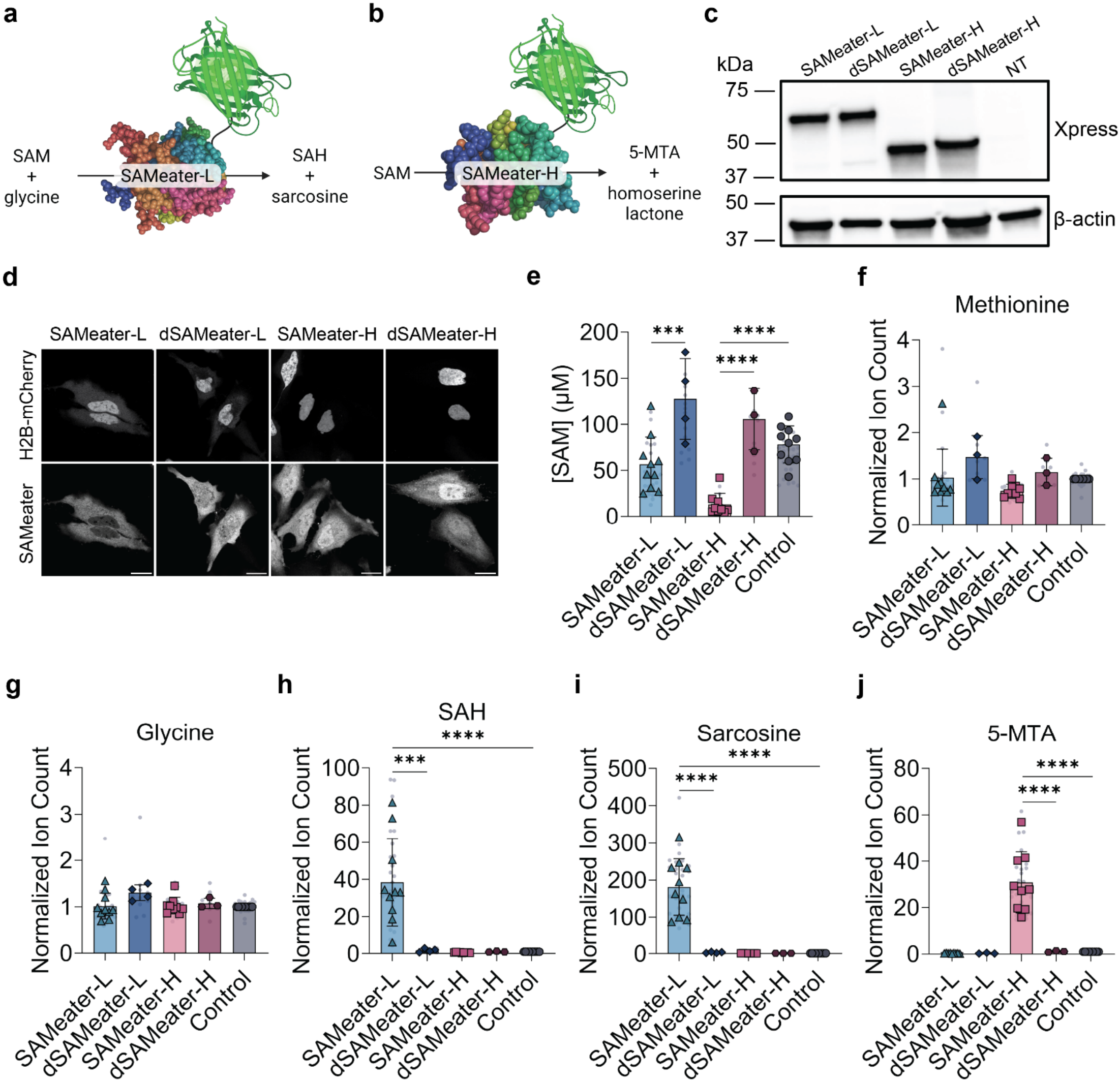
Development of SAMeater to decrease intracellular SAM levels. a. Schematic of SAMeater-L showing the Alphafold3 predicted structure of glycine N-methyltransferase (GNMT) fused to the fluorescent protein EGFP. GNMT consumes SAM by the transferring the methyl group to glycine, producing SAH and sarcosine. Created in BioRender. Dean, T. (2026). b. Schematic of SAMeater-H showing the Alphafold3 predicted structure of SAM lyase fused to the fluorescent protein EGFP. SAM lyase degrades SAM into 5-MTA and homoserine lactone. Created in BioRender. Dean, T. (2026). c. Western blot of Xpress-fused SAMeater expression in HeLa cells, as well as non-transfected (NT) control cells. Representative images from one of three independent experiments. d. Representative images of HeLa cells co-expressing SAMeaters and H2B-mCherry. Scale bar represents 20 μm. e. Quantification of SAM levels by LC-MS (n=3-10 independent experiments with 3 technical replicates). ***P<0.001, ****P<0.0001; ordinary one-way ANOVA with Tukey’s multiple comparisons test. f-j. Normalized ion count for (f) methionine, (g) glycine, (h) SAH, (i) sarcosine, and (j) 5-MTA measured by LC-MS (n=3-10 independent experiments with 3 technical replicates). Ion counts were normalized to the average ion count of Control. ***P<0.001, ****P<0.0001; ordinary one-way ANOVA with Tukey’s multiple comparisons test. For all graphs, technical replicates are shown in small, gray circles, and the average of each independent experiment is shown in a colored symbol. P values > 0.05 are not shown. Control: mClover-mRuby control cells.

To establish appropriate experimental controls, we generated catalytically inactive variants by introducing N140S and G55D substitutions in SAMeater-L and SAMeater-H, respectively^23,25^. These variants, collectively referred to as dSAMeater, serve as negative controls. All SAMeater constructs expressed well in HeLa cells (Fig. 3c). Fluorescence microscopy revealed that SAMeater-L was predominantly localized in the cytosol and largely excluded from the nucleus, whereas SAMeater-H is localized to both the cytoplasm and nucleus (Fig. 3d). To validate the dSAMeater variants as effective negative controls, we measured SAM, methionine, glycine, SAH, sarcosine, and 5-MTA using LC-MS. Both dSAMeater variants did not significantly alter SAM levels relative to mClover-mRuby control, whereas SAMeater-L and SAMeater-H decreased SAM levels by about half and 10-fold, respectively, while not significantly changing methionine levels (Fig. 3e-f).

Consistent with SAMeater-L activity, glycine levels remained relatively unchanged, while the reaction products SAH and sarcosine increased significantly (Fig. 3g-i). Similarly, SAMeater-H significantly increased the reaction product 5-MTA (Fig. 3j).

To assess the broader applicability of SAMeater, we expressed SAMeater in additional cell lines, including Hepa 1-6 and 3T3-L1 cells (Supplementary Fig. 3j and 3p). SAMeater-H retains its robust capability of decreasing SAM levels while SAMeater-L activity is slightly diminished in these cell lines (Supplementary Fig. 3k and 3q). Similar to HeLa cells, glycine levels remain unchanged while the reaction products are significantly increased (Supplementary Fig. 3l-o and 3r-u).

### SAMeater reduces methylation potential with different mechanisms

To investigate the impact of depleting SAM on the methionine cycle and related pathways, we performed targeted metabolomics in HeLa cells expressing SAMeater. The two SAMeater constructs exhibit distinct metabolic profiles, with changes in the abundance of numerous metabolites (Supplementary Fig. 4a). As expected, both SAMeater constructs also exhibited decreased SAM at different magnitudes while also increasing their respective reaction products (Fig. 4a-b). We found N-methylnicotinamide is decreased in both conditions, suggesting reduced methylation potential of the cell as SAM is used by nicotinamide N-methyltransferase (NNMT) to methylate nicotinamide for clearance. Cystathionine was increased in SAMeater-L, but decreased in SAMeater-H, highlighting the different mechanisms of SAM consumption. SAMeater-L produces SAH, which can be hydrolyzed to HCY and enter the transsulfuration pathway to generate cystathionine. In contrast, SAMeater-H produces 5-MTA without directly generating precursors for the transsulfuration pathway. These two different mechanisms for decreasing intracellular SAM may distinctly alter substrate availability for the transsulfuration pathway and explain the opposing cystathionine abundance.

**Figure 4.**
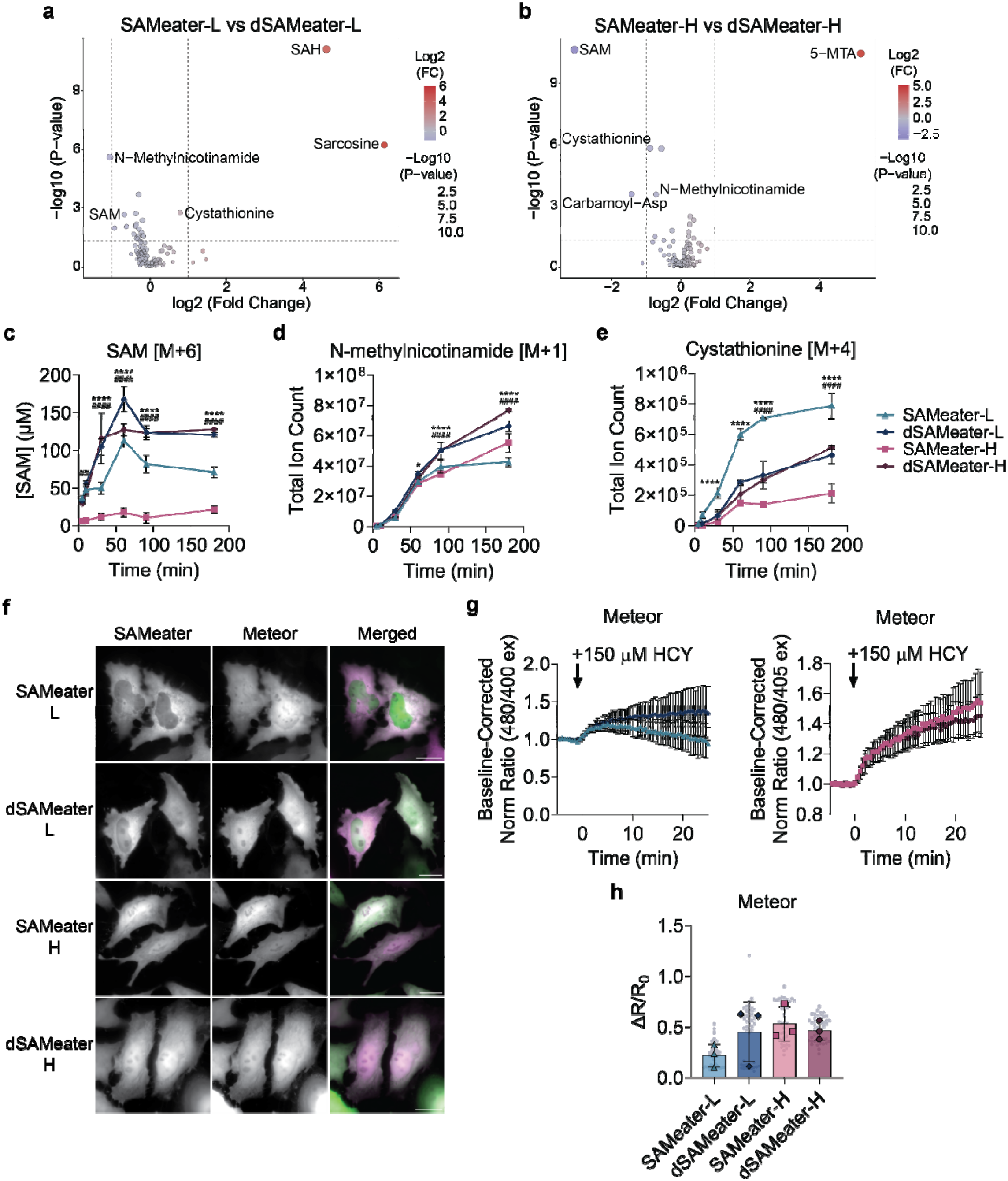
SAMeater reduces methylation potential with different mechanisms. a-b. Targeted metabolomics volcano plot comparing HeLa cells expressing (a) SAMeater-L versus dSAMeater-L and (b) SAMeater-H versus dSAMeater-L. Dots are colored based on their Log_2_ fold change (FC) value. Each dot represents a metabolite that is colored by log_2_FC (red=increased abundance, blue=decreased abundance) and sized by -log_10_P value. Dashed lines indicate significance thresholds of |log_2_FC > 1| and P<0.05. c. Total ion count of [M+6] SAM labeling in HeLa cells expressing (d) SAMeater-L and dSAMeater-L and (e) SAMeater-H and dSAMeater-H. ****P<0.0001, ^##^P<0.01, ^####^P<0.0001; two-way ANOVA with Šídák’s multiple comparisons test. Representative data from one of two independent experiments. d-e. Total ion count of (d) [M+1] N-methylnicotinamide and (e) [M+4] cystathionine labeling in HeLa cells expressing SAMeaters and dSAMeaters. *P<0.05, ****P<0.0001, ^####^P<0.0001; two-way ANOVA with Tukey’s multiple comparisons test. Representative data from one of two independent experiments. f. Representative images of HeLa cells co-expressing Meteor with either SAMeaters or dSAMeaters. Scale bar represents 20 μm. g. Normalized response of untargeted Meteor to 150μM homocysteine addition in HeLa cells expressing SAMeater-L and dSAMeater-L (left) and SAMeater-H and dSAMeater-H (right) (n=3 independent experiments). h. Maximum ratio change of Meteor in response to 150μM homocysteine addition in HeLa cells expressing SAMeaters and dSAMeaters (n=3 independent experiments with n=52 cells for SAMeater-L, n=43 cells for dSAMeater-L, n=40 cells for SAMeater-H, and n=45 cells for dSAMeater-H). For graph (h) individual cells are shown in small, gray circles, and the average of each independent experiment is shown in a colored symbol. P values > 0.05 are not shown.

Given the distinct metabolic profiles of the two SAMeater constructs, we next examined how their respective mechanisms of SAM depletion influence methionine dynamics using kinetic stable-isotope tracing with [U-^13^C_5_,^15^N]methionine. Similar to our previous experiments, we added tracer to the media of HeLa cells and observed relatively stable labeling of intracellular methionine throughout the time course (Supplementary Fig. 4b-c). Expression of either SAMeater led to reduction in the amount of m+6 SAM over time consistent with reduced total pool size (Fig. 4c). The respective reaction products of both SAMeaters showed progressive increased labeling over the course of three hours indicating increased flux of their respective reactions (Supplementary Fig. 4d-f). N-methylnicotinamide exhibited modest reduced labeling at later time points in SAMeater-expressing cells relative to their corresponding dSAMeater reflecting decreased n-methylnicotinamide pools (Fig. 4d). Consistent with the targeted metabolomics, the rate of cystathionine labeling increased in SAMeater-L expressing cells and decreased in SAMeater-H expressing cells indicating an increase and decrease in flux through transsulfuration, respectively (Fig. 4e). Of note, SAMeater-L induced the rate of cystathionine production more robustly than SAMulator-H (Fig. 2f), suggesting that increased SAM synthesis flux is not sufficient to activate transsulfuration and suggesting the levels of SAH or homocysteine may play an important role.

We then studied real-time methionine dynamics through co-expression of SAMeater or dSAMeater fused to mScarlet with Meteor (Fig. 4f). Following supplementation with the methionine precursor HCY, we monitored changes in Meteor response in real time. SAMeater-L expressing cells exhibited reduced methionine accumulation relative to dSAMeater cells (Meteor response, SAMeater-L ΔR/R0 0.096 ± 0.067, dSAMeater-L ΔR/R0 0.146 ± 0.024; Fig. 4g-h). In contrast, methionine accumulation was comparable between SAMeater-H and dSAMeater-H (Meteor response, SAMeater-H ΔR/R0 0.201 ± 0.032, dSAMeater-H ΔR/R0 0.123 ± 0.018; Fig. 4g-h). Because SAMeater-H produces 5-MTA, a precursor of methionine synthesis through the methionine salvage pathway, SAMeater-H expressing cells may prefer using 5-MTA for methionine regeneration rather than HCY remethylation. This preference for a specific methionine precursor potentially explains the similar Meteor response for both SAMeater-H and dSAMeater-H.

### Physiological SAM levels primarily impact RNA methylation

As SAM serves as the methyl donor for numerous methyltransferases (MTs), we next examined whether changes in intracellular SAM availability influenced cellular methylation. Using reported Michaelis constants (K_m_) for SAM, we modeled the relative activities of individual SAM-dependent MTs across a range of SAM concentrations (Fig. 5a, Supplementary Fig. 5a)^26^. At the average intracellular SAM concentration measured by LC-MS in across our GEMM conditions, predicted activity suggest little to no impact on most methyltransferases including DNA methyltransferases (DNMT1, DNMT3A, and DNMT3B) several histone lysine MTs (including SET7 and SUV39H1), and the RNA MT complex METTL3/METTL14 as all were predicted to be near saturation (Fig. 5a, vertical “control” line). In contrast, the RNA MT METTL16 and histone MT Set8 remained below their maximal predicted activities, suggesting that these MTs are more responsive to changes in SAM availability. PEMT, GNMT, PRDM9 also exhibit K_m_ values within our manipulated range, but they are not expressed in HeLa cells.

**Figure 5.**
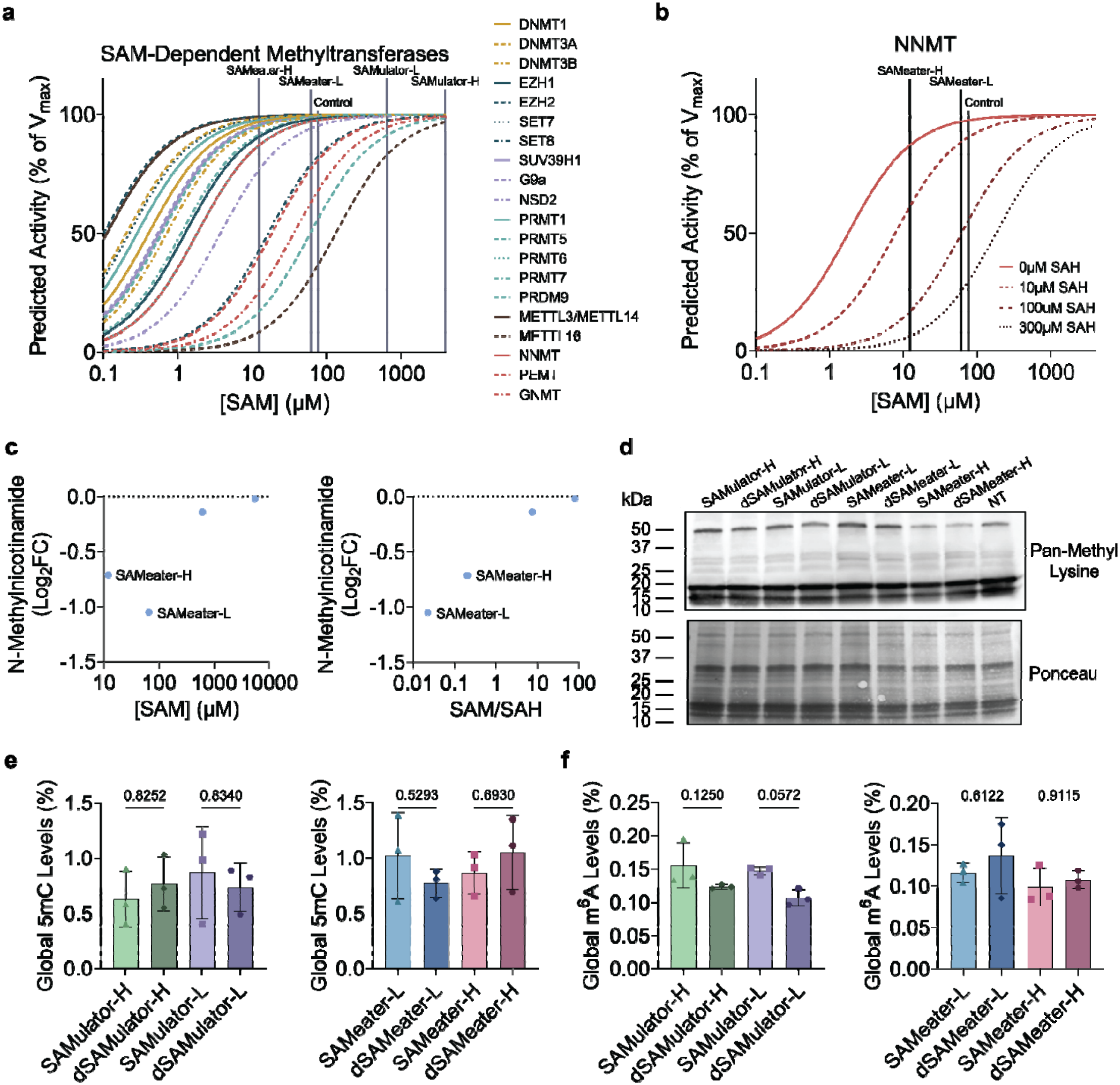
Physiological SAM levels primarily impact RNA methylation. a. Predicted activity of SAM-dependent methyltransferases (MT) across increasing SAM concentrations. Each curve represents an individual MT, with activity expressed as a percentage of its maximum velocity (V_max_). DNMT1, DNA methyltransferase 1; DNMT3A, DNA methyltransferase 3A; DNMT3B, DNA methyltransferase 3B; EZH1, enhancer of zeste homolog 1; EZH2, enhancer of zeste homolog 2; SET7, SET domain-containing lysine methyltransferase 7; SET8, SET domain-containing protein 8; SUV39H1, suppressor of variegation 3-9 homolog 1; G9a, euchromatic histone lysine methyltransferase 2; NSD2, nuclear receptor-binding SET domain protein 2; PRMT1, protein arginine methyltransferase 1; PRMT5, protein arginine methyltransferase 5; PRMT6, protein arginine methyltransferase 6; PRMT7, protein arginine methyltransferase 7; PRDM9, PR domain-containing protein 9; METTL3/METTL14, methyltransferase-like protein 3/14 complex; METTL16, methyltransferase-like protein 16; NNMT, nicotinamide N-methyltransferase; PEMT, phosphatidylethanolamine N-methyltransferase; GNMT, glycine N-methyltransferase. b. Predicted activity of NNMT across increasing SAM and SAH concentrations. Each curve represents NNMT activity in response to varying concentrations of SAH, with activity expressed as a percentage of its maximum velocity (V_max_). c. Log_2_FC N-methylnicotinamide abundance versus log_10_-transformed [SAM] (left) and SAM/SAH ratio (right). d. Western blot of pan-methyl lysine levels in HeLa cells expressing SAMulators and SAMeaters. Quantification shown in (e). Representative images from one of two independent experiments. e. Global 5mC DNA methylation levels of SAMulators (left) and SAMeaters (right) expressed as a percentage. P-values are indicated, Šídák’s multiple comparisons test (n=3 independent experiments). f. Global m^6^A RNA methylation levels of SAMulators (left) and SAMeaters (right) expressed as a percentage. P-values are indicated, Šídák’s multiple comparisons test (n=3 independent experiments).

Interestingly, published K_m_ values for NNMT suggest that it also should be nearly saturated in all our experimental conditions, but we observed decreased production of N-methylnicotinamide in our SAMeater conditions. Interestingly, N-methylnicotinamide levels were more perturbed by SAMeater-L than SAMeater-H despite greater depletion of SAM levels by SAMeater-H (Fig. 4a-b). While SAMeater-L only decreases SAM by about 2-fold on average, it causes a large induction of SAH production leading to an approximately 38.5-fold change in SAH levels (Fig. 3h). Previous measurements of SAH in HeLa cells suggest a baseline concentration around 7-14 μM putting SAMeater-L between 269 μM and 539 μM^27^. Therefore, our observation that NNMT activity is impacted by SAMeater-L suggests that its activity is not only governed by SAM concentrations, but SAM/SAH ratios. Using the Michaelis-Menton equation for competitive inhibition that accounts for the published K_i_ of NNMT for SAH of 3 μM we modeled enzyme activity in different concentrations of SAH^28^. We find that that predicted activity of NNMT in the SAM and SAH conditions induced by SAMeater-L to be less than in the predicted activity with the concentrations of SAM and SAH induced by SAMeater-H (Fig. 5b). We then plotted n-methylnicotinamide versus either SAM concentrations or SAM/SAH ratios and found a better correlation with SAM/SAH ratio (Fig. 5c). Thus, our suite of SAM manipulators enabled us to identify an example of a methyltransferase whose activity is impacted by SAM/SAH ratios more than SAM levels alone due to product inhibition by SAH.

To determine whether predicted differences in MT activity are reflected in cellular methylation levels, we examined global histone, DNA, and RNA methylation in HeLa cells expressing SAMulators or SAMeaters and their corresponding dSAMulator or dSAMeater. We first assessed global histone lysine methylation by Western blotting and observed minimal changes across conditions (Fig. 5d). Similarly, global DNA methylation, measured by 5-methylcytosine (5mC) abundance, showed no significant change by either SAM elevation or depletion (Fig. 5e). Global RNA methylationmeasured by N^6^-methyladenosine (m^6^A) abundance also showed no significant change relative to control, but a trend toward increased m^6^A with our SAMulators (Fig. 5f).

Together, these findings suggest that global methylation levels remain relatively stable in response to SAM manipulation, and that changes are likely to be dependent on a small subset of methyltransferases with low K_m_ for SAM or significant inhibition by SAH or MTA.

### Bidirectional SAM manipulation drives distinct functional consequences

Because the methyltransferases that are predicted to have a response in our experiments are histone and RNA methyltransferases, we next focused on gene expression and RNA stability. To determine how manipulating SAM levels influences gene expression and RNA levels, we performed RNA-seq on HeLa cells expressing SAMulator-H or dSAMulator-H. We found significant changes in gene expression when SAM levels are elevated, with 1,206 upregulated genes and 722 downregulated genes. (Fig. 6a). We similarly performed transcriptomics on HeLa cells expressing SAMeater-H or dSAMeater-H and observed 800 upregulated genes and 465 downregulated genes (Fig. 6b).

**Figure 6.**
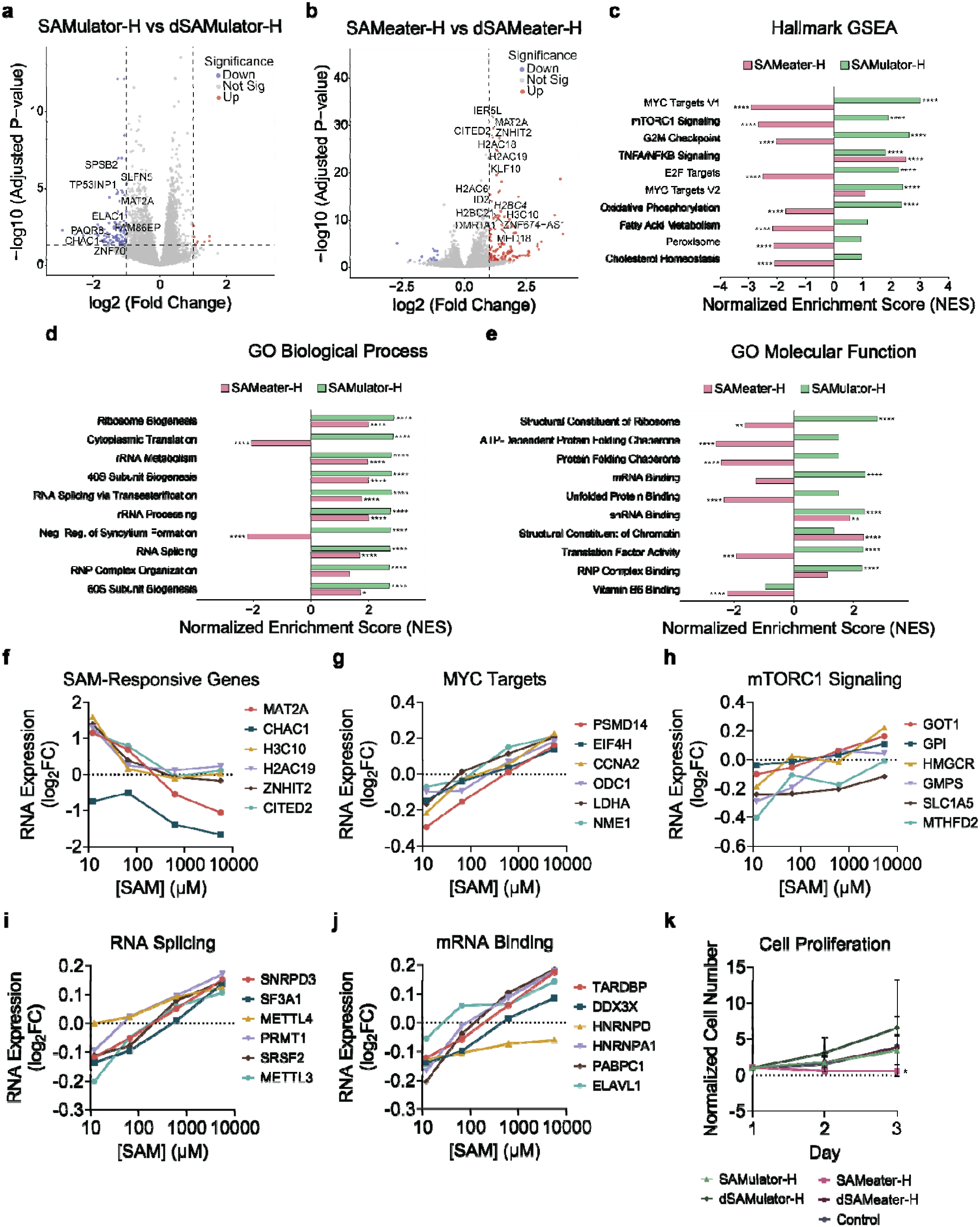
Bidirectional SAM manipulation drives distinct functional consequences. a-b. RNA-sequencing volcano plot comparing HeLa cells expressing (a) SAMulator-H versus dSAMulator-H and (b) SAMeater-H versus dSAMeater-H. Genes with significant expression changes at a false discovery rate (FDR) of 5% are indicated in blue (downregulated) and red (upregulated). Genes that are not significant are indicated in gray. Dashed lines indicate significance thresholds of |log_2_FC > 1| and P<0.05. c-e. Hallmark gene set enrichment analysis (GSEA) (c), Gene Ontology (GO) biological process (d), and GO molecular function (e) of SAMulator-H versus dSAMulator-H and SAMeater-H with dSAMeater-H. f-j. Log_2_FC gene expression versus log_10_-transformed [SAM] (µM) for (f) SAM-responsive genes, (g) MYC targets, (h) mTORC1 signaling, (i) RNA splicing, and (j) mRNA binding. MAT2A, methionine adenosyltransferase 2A; CHAC1, ChaC glutathione specific gamma-glutamylcyclotransferase 1; H3C10, H3 clustered histone 10; H2AC19, H2A clustered histone 19; ZNHIT2, zinc finger HIT-type containing 2; CITED2, Cbp/p300 interacting transactivator with ED-rich tail 2; PSMD14, proteasome 26S subunit, non-ATPase 14; EIF4H, eukaryotic translation initiation factor 4H; CCNA2, cyclin A2; ODC1, ornithine decarboxylase 1; LDHA, lactate dehydrogenase A; NME1, NME/NM23 nucleoside diphosphate kinase 1; GOT1, glutamic-oxaloacetic transaminase 1; GPI, glucose-6-phosphate isomerase; HMGCR, 3-hydroxy-3-methylglutaryl-CoA reductase; GMPS, guanosine monophosphate synthase; SLC1A5, solute carrier family 1 member 5; MTHFD2, methylenetetrahydrofolate dehydrogenase (NADP⁺ dependent) 2, methenyltetrahydrofolate cyclohydrolase; SNRPD3, small nuclear ribonucleoprotein D3 polypeptide; SF3A1, splicing factor 3a subunit 1; METTL4, methyltransferase 4, N6-adenosine; PRMT1, protein arginine methyltransferase 1; SRSF2, serine and arginine rich splicing factor 2; METTL3, methyltransferase 3, N6-adenosine-methyltransferase complex catalytic subunit; TARDBP, TAR DNA binding protein; DDX3X, DEAD-box helicase 3 X-linked; HNRNPD, heterogeneous nuclear ribonucleoprotein D; HNRNPA1, heterogeneous nuclear ribonucleoprotein A1; PABPC1, poly(A) binding protein cytoplasmic 1; ELAVL1, ELAV like RNA binding protein 1. k. Cell proliferation assay of HeLa cells expressing SAMulator-H, dSAMulator-H SAMeater-H, and dSAMeater-H (n=3 independent experiments). *P<0.05; two-way ANOVA with Tukey’s multiple comparisons test.

Hallmark gene set enrichment analysis (GSEA) revealed opposing pathway enrichment patterns following SAMulator- and SAMeater-mediated SAM elevation and depletion, respectively (Fig. 6c). Notably, MYC targets V1, mTORC1 signaling, oxidative phosphorylation, and several cell cycle-related pathways (i.e. G2/M checkpoint) exhibited contrasting enrichment patterns. Gene Ontology (GO) enrichment analyses further revealed alterations in biological processes and molecular functions associated with RNA processing, ribosome biogenesis, and protein synthesis (Fig. 6d-e). Interestingly, ribosome biogenesis, rRNA processing, and RNA splicing were positively enriched in both SAMulator and SAMeater conditions, suggesting a common transcriptional response.

Expression of *MAT2A* is reported to be regulated by METTL16 in response to changes in SAM availability to maintain SAM homeostasis in the cell^30^. As our suite of SAM manipulators allows us to achieve graded manipulation of SAM levels in cells, we sought to identify genes whose expression varies with intracellular SAM availability. Of the genes that had significantly changed expression with SAMulator or SAMeater, we compared the gene expression changes (Log_2_FC) against log_10_-transformed average SAM concentrations across cells expressing SAMulator-H, SAMulator-L, SAMeater-L, and SAMeater-H. Consistently, *MAT2A* exhibited a strong negative correlation with SAM concentrations (Fig. 6f). Expression of other genes with known m^6^A methylation are negatively correlated with SAM concentrations, including glutathione-specific gamma-glutamylcyclotransferase 1 (CHAC1) involved in glutathione metabolism, H3 clustered histone 10 (H3C10) and H2A clustered histone 19 (H2AC19) associated with chromatin organization, zinc finger HIT-type containing 2 (ZNHIT2) involved in RNA processing, and Cbp/p300 interacting transactivator with ED-rich tail 2 (CITED2) in transcriptional regulation (Fig. 6f)^31^. We then analyzed genes associated with select GSEA and GO enrichments further revealed a positive correlation between SAM availability and MYC targets, mTORC1 signaling, RNA splicing, and mRNA binding (Fig. 6g-j). Together, these findings suggest that the effects of intracellular SAM availability influence transcriptional programs beyond just regulation of SAM metabolism.

Other cellular processes we identified as affected by SAM modulation include cell growth and proliferation. We found opposing enrichment of cell growth-related pathways, and sought to determine how bidirectional SAM manipulation affect cell proliferation in HeLa cells. While SAMulator-H had modest suppression of proliferation relative to dSAMulator-H, SAMeater-H markedly impaired cell growth with minimal growth over three days (Fig. 6k). These data suggest a goldilocks effect of SAM, where both too little and too much interfere with cell growth.

## Discussion

We have developed a suite of bidirectional manipulators of SAM, capable of altering SAM levels in mammalian cells. We demonstrated SAMulator elevates SAM levels in cells, while SAMeater decreases SAM levels. For each manipulator, we generated high (SAMulator-H, SAMeater-H), and low (SAMulator-L, SAMeater-L) variants that result in graded control of intracellular SAM levels. Along with respective controls, our suite of SAM manipulators represents the development of bidirectional enzyme-based tools to precisely manipulate SAM levels in cells. This toolkit will allow for the mechanistic investigation of the role of SAM in cell fate decisions, disease development, and longevity.

We find that SAM manipulation primarily changes other methionine cycle metabolites, dependent on mechanism of action. SAMulator-H and SAMulator-L exhibit complementary impacts on the methionine cycle, with SAM, 5-MTA, and cystathionine all elevated compared to respective d-SAMulator control, but with different magnitudes of change, which reflects the amount of SAM each manipulator produces. SAMeater-H and SAMeater-L have similar impacts on the methionine cycle and cellular methylation potential, but this is dependent on mechanism of action. Furthermore, by combining our developed manipulators with Meteor, a biosensor for methionine, real-time dynamics of methionine metabolism can be achieved. For instance, we found with SAMulator-H, supplementing cells with homocysteine resulted in slightly increased accumulation of methionine compared to dSAMulator-H control, suggesting that cells are increasing flux of homocysteine to methionine to meet the increased demand of methionine through the methionine cycle. Conversely, SAMeater-expressing cells accumulate methionine similar to dSAMeater control, suggesting that for SAMeater, flux through the methionine cycle is similar. Thus, SAMulator and SAMeater enable manipulation of the methionine cycle.

Methylation of DNA, RNA, and proteins is accomplished by a variety of methyltransferases, whose activity depends on available SAM. When investigating the SAM-responsiveness of multiple methyltransferases, we found that most DNA and protein methyltransferases are predicted to be working near their maximum velocity at physiological SAM concentrations, with only a few methyltransferases not saturated (Fig 5a). Corresponding to this, we found that increasing or decreasing SAM levels only appeared to modestly impact RNA methylation. When we probed this further, we found significant changes in mRNA abundance in many mRNAs reported to have altered m^6^A methylation. Suppression of cellular methylation potential using SAMeater-H resulted in a larger number of differentially expressed genes compared to SAMulator-H, suggesting decreased m^6^A methylation could be impacting mRNA abundance. Unique to our suite of tools, we can achieve graded changes in SAM levels, as each SAM manipulator results in a different average concentration of SAM in cells. Levels of mRNA for genes including *MAT2A* are known to correlate with SAM concentration due to methylation by METTL16^30,31^. When we probed our data further, we found correlations in mRNA abundance to SAM concentration. For instance, we found the abundance of several genes, including *MAT2A*, correlate with SAM levels manipulated by SAMeater and SAMulator. This would suggest changes in METTL16 activity at different SAM concentrations. Thus, manipulation of SAM could allow for alteration of activity of other high K_M_ methyltransferases.

GSEA revealed that cell proliferation pathways were differentially regulated by SAMulator and SAMeater. We found that significantly decreasing SAM levels using SAMeater-H resulted in suppressed cell proliferation. Increasing SAM with SAMulator did not have as strong an impact on cell proliferation, but still suppressed cell growth, indicating that too much or too little SAM is detrimental to cell function.

Overall, we have developed an arsenal of bidirectional manipulators of SAM. We can precisely manipulate SAM levels in cells, enabling future investigations into the role of SAM in cell function, cell state, and longevity.

## Materials and Methods

### Small molecules

L-homocysteine (AA Blocks, Cat# AA0037CV), S-adenosyl-L-methionine (methyl-^2^H_3_, 99.55%), L-methionine (^13^C_5_-^15^N_1_, 95%) (Millipore Sigma, Cat# 608106-250MG), Thymidine (Millipore Sigma, Cat# T9250-1G), Nocodazole (Sigma Millipore, Cat# 487928-10MG).

### Plasmid generation

Sequences based on M. *musculus* MAT, H. *sapiens* MAT, E. *coli* MAT, M. *smegmatis* MAT, P. *falciparum* MAT, M. *jannaschii* MAT, M. *musculus* GNMT, Bacteriophage T3 SAM lyase, Svi3-3 SAM lyase, P. *horikoshii* SAM hydrolase, and T. *fusca* SAM hydrolase were codon-optimized and synthesized with ThermoFisher GeneArt Gene Synthesis Service. These sequences, together with either mScarlet or EGFP, were amplified by PCR using RepliQa (Quantabio, Cat# 95200-100) and subsequently purified via agarose gel extraction (ThermoFisher Scientific, Cat# K210025). The pcDNA3 backbone was double digested using BamHI (ThermoFisher Scientific, Cat# FD0054) and EcoRI (ThermoFisher Scientific, Cat# FD0274) restriction enzymes, and purified via agarose gel extraction. The resulting fragments were cloned into the pcDNA3 backbone using Gibson Assembly (Fisher Scientific, Cat# A46628) and transformed into DH5α competent cells (ThermoFisher Scientific, Cat# 18265017). Successful clones were confirmed by whole plasmid sequencing (Plasmidsaurus).

After identification of M. *musculus* MAT and P. *falciparum* MAT as effective SAMulator candidates and M. *musculus* GNMT and Bacteriophage T3 lyase as effective SAMeater candidates, catalytically inactive controls were generated via QuikChange site-directed mutagenesis using Phusion High Fidelity DNA Polymerase (ThermoFisher Scientific Cat # F530L) and primers listed in Supplementary Table 1. The sequence for the P. falciparum MAT catalytically inactive control was synthesized with ThermoFisher GeneArt Gene Synthesis Service. M. musculus MAT, P. falciparum MAT, M. musculus GNMT, and Bacteriophage T3 SAM lyase carried the R265H, R260H, N139S, and G55D substitutions, respectively.

### Cell culture and transfection

HeLa (ATCC, Cat# CRM-CCL-2), Hepa 1-6 (ATCC, Cat# CRL-1830), and 3T3-L1 (ATCC, Cat# CL-173) were cultured at 37°C with 5% CO_2_ in either Advanced Dulbecco’s Modified Eagle Medium (Advanced DMEM, ThermoFisher Scientific, Cat# 12491015) or Dulbecco’s Modified Eagle Medium (DMEM, ThermoFisher Scientific, Cat# 10569010) containing 4.5g/L glucose, glutaMAX supplement, sodium pyruvate, 10% fetal bovine serum (Avantor, Cat# 76419-584), and 100 U/mL penicillin-streptomycin (Fisher Scientific Cat# 15-140-122). Routine mycoplasma checks were performed using a PCR mycoplasma detection kit (Fisher Scientific, Cat# AAJ66117AMJ).

For transfection, all cells were plated at 50-70% confluency and transfected 24-48 hrs after plating. Transfections for HeLa were conducted one day prior to experiments using 500ng plasmid DNA, Opti-MEM (ThermoFisher Scientific, Cat# 31985070), and FugeneHD (Promega, Cat# E5911) following manufacturer’s protocol. Transfections for Hepa 1-6 and 3T3-L1 were conducted one day prior to experiments using 1-1.5ug plasmid DNA, Opti-MEM, and TransIT-X2 (Mirus, Cat# MIR 6000). Experiments were performed 24 hrs post-transfection.

### Western blotting

HeLa and Hepa 1-6 cells were seeded at 500k-1 million cells and 3T3-L1 were seeded at 200k cells per 6 cm dish. Cells were transfected 24-48 hrs later and harvested 24 hrs post-transfection. The cells were washed with cold DPBS and lysed in lysis buffer (mammalian protein extraction reagent (M-PER, ThermoFisher Scientific, Cat# 78501), Pierce™ protease inhibitor mini tablets, EDTA-free (ThermoFisher Scientific, Cat# A32955), Pierce™ phosphatase inhibitor mini tablets (ThermoFisher Scientific, Cat# A32957)). Lysates were vortexed, incubated on ice, and clarified by centrifugation at 12,000 rpm for 20 min at 4°C. Protein concentrations were determined by BCA assay (ThermoFisher Scientific, Cat# 23225), and 25 µg of protein per sample was loaded and resolved by 4-15% SDS-PAGE (Bio-Rad, Cat# 4568084). The protein samples were transferred to a nitrocellulose membrane (Bio-Rad, Cat# 1704158) using the Trans-Blot® Turbo™ Transfer System (Bio-Rad, Cat# 1704150). Membranes were blocked in 5% BSA (Fisher Scientific, Cat# 52-171-00G) in TBS-T (20 mM Tris, 150 mM NaCl, 0.05% Tween-20) for 1 hr and incubated with Anti-Xpress (ThermoFisher Scientific, Cat# R910-25; 1:2,000), Anti-β actin (Cell Signaling, Cat# 3700S; 1:2,000), or Anti-pan methyl lysine (AbCam, Cat# ab7315, 1:2,000) antibodies overnight at 4°C. After washing, membranes were incubated with an HRP-conjugated Goat Anti-Mouse or Goat Anti-Rabbit secondary antibody (Bio-Rad, Cat# 1706516 and 1706516, 1:10,000) for 1 hr at room temperature, and proteins were visualized using Clarity™ Western ECL substrate (Bio-Rad, Cat# 1705060) and imaged using Azure imager 600.

### Histone extraction

HeLa cells were seeded at 1-2 million cells per 10 cm dish. Cells were transfected 24-48 hrs later and harvested 24 hrs post-transfection. The cells were washed with cold DPBS and lysed in hypotonic buffer (10 mM HEPES, 10 mM KCL, 1.5 mM MgCl_2_, 0.5 mM dithiothreitol (DTT, ThermoFisher Scientific, Cat# R0861)), Pierce™ protease inhibitor mini tablets, EDTA-free (ThermoFisher Scientific, Cat# A32955), Pierce™ phosphatase inhibitor mini tablets (ThermoFisher Scientific, Cat# A32957)) for 1 hr at 4°C. Nuclei were pelleted by spinning at 10,000 x g for 10 min at 4°C, 0.2N sulfuric acid was added to nuclei pellet, and incubated overnight at 4°C to selectively solubilize histones and precipitate out DNA or other nuclear proteins. Histones were precipitated out of solution with trichloroacetic acid, pelleted at 16,000 x g for 10min at 4°C, washed with ice-cold acetone, and resuspended in water. Protein samples were determined by BCA assay and 12.5 µg of protein per sample was used for Western blotting.

### Metabolite extraction from adherent cell cultures for LC-MS analysis

HeLa and Hepa 1-6 cells were seeded at 150-300k per well and 3T3-L1 cells were seeded at 80k cells per well in 6-well plates, with each transfected construct prepared in triplicate. Cells were transfected 24-48 hrs later and harvested 24 hrs post-transfection. Packed cell volume (PCV) was determined using an additional, non-transfected well. On the day of harvest, the cells in the additional well were briefly washed, incubated with TrypLE™ (ThermoFisher Scientific, Cat# 12563011). The cell suspension was transferred to PCV tubes (Millipore Sigma, Cat# Z760986) and centrifuged at 2,500 x g for 1 min. Polar metabolites were extracted using 80% ice-cold MeOH at a 50:1 of MeOH to packed cell volume. For the kinetic stable isotope tracing time course, transfected cells were briefly washed and incubated with [^13^C_5_-^15^N_1_]methionine-labeled media (DMEM w/o cysteine, methionine (US Biological, Cat# D9813-L), dialyzed FBS (ThermoFisher Scientific, Cat# 26400044), cysteine (ThermoFisher Scientific, Cat# A10435.30), L-methionine (^13^C_5_-^15^N_1_, 95%) (Millipore Sigma Cat# 608106-250MG)) for the indicated time points. The transfected wells were briefly washed, 80% ice-cold MeOH was added, and the plates incubated on dry ice for 10 min. The wells were then scraped with cell scrapers (Genesee Scientific, Cat# 25-270), and the cell suspension was transferred to tubes kept on dry ice. The samples were then vortexed for 20 s and centrifuged at 16,000 x g for 10 min at 4°C. The supernatant was transferred to clean microcentrifuge tubes and a second centrifugation step was performed under identical conditions to remove residual cellular debris. The clarified supernatant was transferred to LC-MS vials (ThermoFisher Scientific, Cat# 6ERV11-03PPC, Cat# 6ARC11ST1OR) and stored at -80°C until LC-MS analysis.

### Metabolite measurement by LC-MS analysis

Metabolites were separated using a Waters BEH z-HILIC column (150 × 2.1 mm, 2.7 µm) connected to a ThermoFisher Scientific Orbitrap Exploris™ 480 mass spectrometer with a heated electrospray ionization (H-ESI) source. In positive ionization mode, the spray voltage was set to 3.5 kV, the heated capillary temperature to 320°C, the sheath gas flow to 35, the auxiliary gas flow to 10, and the sweep gas flow to 1. The same gas-flow parameters were used in negative-ionization mode, but with a spray voltage of 2.5 kV. The column temperature was maintained at 25°C, and the autosampler at 4°C. The mobile phase consisted of Solvent A: 10 mM ammonium bicarbonate in water (pH ∼9.1) and Solvent B: 95% acetonitrile/5% water. Chromatographic separation was conducted at 0.18 mL/min with the following gradient: 0-1 min, 95% B; 1-15 min, linear decrease to 45% B; 15-19 min, 45% B; 19-22 min, ramp back to 95% B; 22-34.5 min, 95% B for re-equilibration.

MS data was acquired using data-dependent acquisition (DDA) mode with polarity switching enabled. Full MS1 scans were collected at 120,000 resolution (m/z 70-1000) with an AGC target of 1 × 10^6. Raw LC-MS data was converted to mzXML format with MSConvert and processed in El MAVEN (v0.12.0). Peak detection, chromatogram alignment, and automated isotope annotation were performed using default settings. Retention times were normalized with external standards, ion intensities were corrected for matrix effects, and peaks were manually curated as needed. Processed peak tables were exported in CSV format for analysis and relative metabolite quantification.

### Epifluorescence imaging and image analysis

Fluorescence microscopy experiments were performed using a Nikon ECLIPSE Ti2 epifluorescence microscope with a CF160 Plan Fluor 40x Oil Immersion Objective Lens (N.A. 1.3, W.D. 0.2 mm, F.O.V. 25 mm; Nikon), a Spectra III UV, V, B, C, T, Y, R, nIR light engine with 380/20, 475/28, and 575/25 LEDs or Spectra III, Custom Spectra III filter sets (440/510/575 and 390/475/555/635/747) stationed in a Ti cube polychroic, a Kinetix 22 back-illuminated sCMOS camera (Photometrics), and a stage-top incubator set to 37 °C (Tokai Hit). The microscope is controlled with NIS-Elements software (Nikon). Exposure times ranged from 100 to 200 ms for Meteor.

HeLa cells were seeded at 75-150k cells per dish in 35 mm glass bottom dishes (Cellvis, Cat# d35-14-1.5-n), transfected 24-48 hrs later and imaged 24 hrs post-transfection. On the day of imaging, the cells were washed three times with 2 mL Hanks’ Balanced Salt Solution (HBSS, ThermoFisher Scientific, Cat# 14065056) containing 20 mM HEPES (pH 7.4) and 2 g/L glucose, then incubated at 37°C with HBSS for 30 min prior to imaging. When imaging cells co-transfected with Meteor and either SAMulator or SAMeater, DMEM was exchanged for methionine-depleted DMEM (DMEM w/o cysteine, methionine (US Biological, Cat# D9813-L), dialyzed FBS (ThermoFisher Scientific, Cat# 26400044), cysteine (ThermoFisher Scientific, Cat# A10435.30)) and cells were incubated at 37°C for 2 hrs prior to imaging. Images were collected using a 40x objective and were taken every 30 seconds for 30 min. After 5 min of baseline imaging, 150 µM homocysteine (AA Blocks, Cat# AA0037CV) was added to cells.

Image analysis was performed as previously described using MATLAB R2024a (MathWorks)^32^. Cell or dishes that were not efficiently transfected, dying, or under or over exposed were excluded from this analysis.

### Confocal imaging

HeLa cells expressing SAMulator or SAMeater variants were imaged using confocal microscopy on a Leica Stellaris 5 DMi8 Confocal Microscope with DMOD WLL (440 nm – 790 nm), HC PL APO 63x/1.40 oil immersion CS2 lens, and a Power HyD S detector. LasX software (Leica) controlled the microscope, and 0.5-8% laser intensities were used to image the cells. Cells expressing SAMulator or SAMeater were washed and incubated in HBSS for 15 minutes prior to imaging.

Global DNA Methylation (5-mC) and RNA Methylation (m^6^A) ELISA HeLa cells were seeded at 300k cells per well in 6-well plates, transfected 24 hrs later, and either genomic DNA or total RNA was extracted using the Purelink^TM^ Genomic DNA Mini Kit (ThermoFisher Scientific, Cat# K182002) and RNeasy Mini Kit (Qiagen, Cat# 74106) according to the manufacturer’s instructions. Global DNA methylation (5-mC) was measured using a MethylFlash ELISA Colorimetric Kit (EpigenTek, Cat# P-1030-96) according to the manufacturer’s instructions. Global RNA methylation (m6A) was measured using EpiQuik ELISA Colorimetric Kit (EpigenTek, Cat# P-9005-96) according to the manufacturer’s instructions.

### RNA-seq

HeLa cells were seeded at 150-300k cells per well in 6-well plates, transfected 24-48 hrs later, and RNA was extracted 24 hrs post-transfection. Total RNA was extracted using the RNeasy Mini Kit (Qiagen, Cat# 74106) according to the manufacturer’s instructions. RNA integrity was assessed using an Agilent TapeStation (courtesy of Matteo Pellegrini) by evaluating the relative abundance of the 18S and 28S rRNA peaks. All groups passed with an RNA Integrity Number (RINe) score of 8.5 or above. RNA samples were submitted to Plasmidsaurus for 3’ end counting RNA-seq using the Illumina NovaSeq X Plus platform.

RNA-sequencing reads were processed using a computational pipeline implemented on the UCLA Hoffman2 Shared Cluster. Raw sequencing reads were quality assessed with FastQC and processed using fastp, with reads required to have a minimum length of 20 bp and an average Phred quality score of at least 20. Using the STAR aligner v.2.7.10a., the trimmed reads were mapped to the H. *sapiens* GRCh38 reference genome with gene annotations from GENCODE release 50. Gene-level read counts were generated using featureCounts from the Subread package v2.1.1., with reads assigned to exons only.

The resulting raw gene counts were then processed in R using the DESeq2 package^33^. Count tables from three biological replicates were merged, fractional counts were rounded to the nearest integer, and genes with fewer than 10 total reads across all samples were excluded. Gene log_2_ fold changes were calculated by comparing cells expressing SAMulator or SAMeater with their corresponding catalytically inactive controls. P values were derived using the Wald test and adjusted using the Benjamini-Hochber method. Genes with an adjusted P value < 0.05 and an absolute log_2_ fold change > 1 were considered differentially expressed. Volcano plots were generated using ggplot2, with log₂ fold changes represented on the x-axis and −log₁₀ adjusted *P* values on the y-axis.

Gene set enrichment analysis (GSEA) was performed using the fgsea package in R and Hallmark gene sets from the Molecular Signatures Database (MSigDB), accessed using the msigdbr package. Genes were ranked by their DESeq2-derived Wald statistics where gene sets containing 15-500 genes were included, and those with a Benjamini-Hochberg-adjusted P value < 0.05 were considered significantly enriched. The top 10 gene sets significantly enriched (FDR-adjusted *P* < 0.05) in either SAMulator- or SAMeater-expressing cells relative to their respective controls were selected based on the largest absolute normalized enrichment score (NES) among significant comparisons. NES for both experimental conditions were visualized using a diverging bar plot generated with ggplot2. Statistical significance was indicated by asterisks corresponding to FDR-adjusted *P* values.

Gene Ontology (GO) enrichment analysis was performed and visualized as described above for Hallmark GSEA, using biological process (BP) and molecular function (MF) gene sets obtained from the MSigDB C5 collection.

### Cell proliferation assay

HeLa cells were seeded at 75k cells per well in 6-well plates, transfected 24 hrs later, and viable cell number was determined 24, 48, and 72 hrs post-transfection. At each time point, cells were briefly washed and dissociated using TrypLE™ (ThermoFisher Scientific, Cat# 12563011). An aliquot of the cell suspension was mixed with Trypan Blue (Thermofisher Scientific, Cat# 15250061) and loaded onto a Countess™ cell counting chamber slide (Thermofisher Scientific, Cat# C10283). Viable cell numbers were determined using a Countess™ 3 FL Automated Cell Counter (Thermofisher Scientific, Cat# AMQAF2000).

### Statistics and reproducibility

Figure preparation and statistical analysis were performed using GraphPad Prism 10 or R. The statistical tests used and P values are reported in all figure legends where applicable. For metabolomics experiments in cells, statistical analyses were performed using the means of the technical replicates within each independent biological replicate. For imaging experiments in cells, statistics were performed using the means of all single cell measurements from each independent experiment. When applicable, data were plotted using the SuperPlots method^34^. The number of trials, number of independent experiments, and technical replicates are reported in all figure legends.

## Data and Resource Availability

Plasmids for SAMulator and SAMeater will be made available with Addgene. All metabolomics data will be deposited with Metabolomics Workbench.

## Author Contribution

T.S.D, D.L.S., and T.T. developed the project. T.S.D., S.B., S.W., A.J., and A.A. performed all western blotting experiments. T.S.D., S.B., and M.J.S. acquired all confocal images. T.S.D., A.J., and K.A.C. performed time course imaging and T.S.D. and K.A.C. analyzed all time course imaging data. T.S.D., S.B., S.W., A.J., and E.D.K. performed metabolomics experiments and T.S.D. and S.W. analyzed all the metabolomics data. T.S.D. performed and analyzed all ELISA experiments. T.S.D. performed and analyzed all RNA-sequencing experiments. D.L.S. and T.T supervised all data collection and analysis. T.S.D. prepared the figures. T.S.D., D.L.S., and T.T. wrote the manuscript. All authors approved of the manuscript prior to submission.

## Acknowledgements

We would like to thank all members of the Schmitt and TeSlaa labs and Steven Clarke for their helpful advice and discussion. This work was supported by the Chan Zuckerberg Initiative (MET-000000000151 to D.L.S. and T.T.), the National Institutes of Health (DP2GM154012 to D.L.S., DP2AT014320 to T.T., T32GM007185 to A.A.), the UCLA Jonsson Comprehensive Cancer Center Fellowship Award (to T.S.D. and K.A.C.), UCLA Eli and Edythe Broad Center of Regenerative Medicine and Stem Cell Research Transformative Technology Development Award, including support from Carol Doumani (to D.L.S.), and UCSD/UCLA Diabetes Research Center Pilot Award (P30 DK063491 to T.T.).

