## Supplemental Figures for "A suite of genetically encoded bidirectional manipulators of S-adenosylmethionine"

Co-corresponding authors email: Danielle L. Schmitt [dlschmitt@ucla.edu](mailto:dlschmitt@ucla.edu); Tara TeSlaa [TTeslaa@mednet.ucla.edu](mailto:TTeslaa@mednet.ucla.edu)

**Supplemental Figures**

Supplemental Figure 1

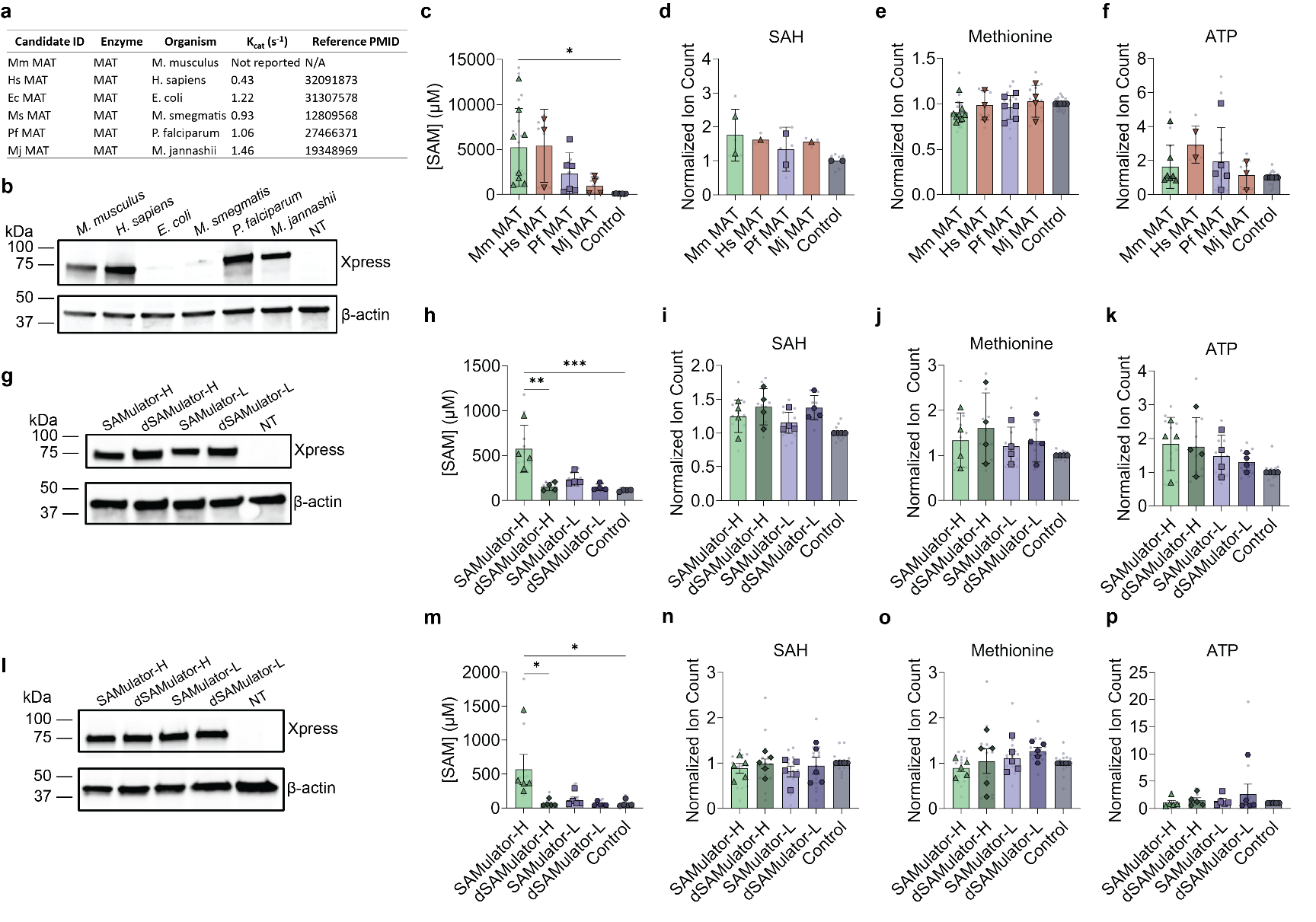

Supplemental Figure 1 Legend

**Supplemental Figure 1. Initial SAMulator Screening and Validation Across Multiple Cell Lines**

a. Table of SAMulator candidates with their respective enzyme, organism, and k_cat_ values.
b. Western blot of Xpress-fused SAMulator candidate expression in HeLa cells, as well as non-transfected (NT) control cells. Representative images from one of three independent experiments.
c. Quantification of SAM levels by LC-MS (n=3-8 independent experiments with 3 technical replicates). *P<0.05; ordinary one-way ANOVA with Tukey’s multiple comparisons test.

d-f. Normalized ion count for (c) SAH, (d) methionine, and (e) ATP measured by LC-MS (n=1-8 independent experiments with 3 technical replicates). Ion counts were normalized to the average ion count of Control.

g. Western blot of Xpress-fused SAMulator expression in Hepa 1-6 cells, as well as non-transfected (NT) control cells. Representative images from one of three independent experiments.
h. Quantification of SAM levels by LC-MS (n=4 independent experiments with 3 technical replicates). **P<0.01, ***P<0.001; ordinary one-way ANOVA with Tukey’s multiple comparisons test.

i-k. Normalized ion count for (h) SAH, (i) methionine, and (j) ATP measured by LC-MS (n=4 independent experiments with 3 technical replicates). Ion counts were normalized to the average ion count of Control.

l. Western blot of Xpress-fused SAMulator expression in 3T3-L1 cells, as well as non-transfected (NT) control cells. Representative images from one of three independent experiments.
m. Quantification of SAM levels by LC-MS (n=4 independent experiments with 3 technical replicates). *P<0.05; ordinary one-way ANOVA with Tukey’s multiple comparisons test.

n-p. Normalized ion count for (m) SAH, (n) methionine, and (o) ATP measured by LC-MS (n=4 independent experiments with 3 technical replicates). Ion counts were normalized to the average ion count of Control.

For all graphs, technical replicates are shown in small, gray circles, and the average of each independent experiment is shown in a colored symbol. P values > 0.05 are not shown. Control: mClover-mRuby expressing cells.

Supplemental Figure 2

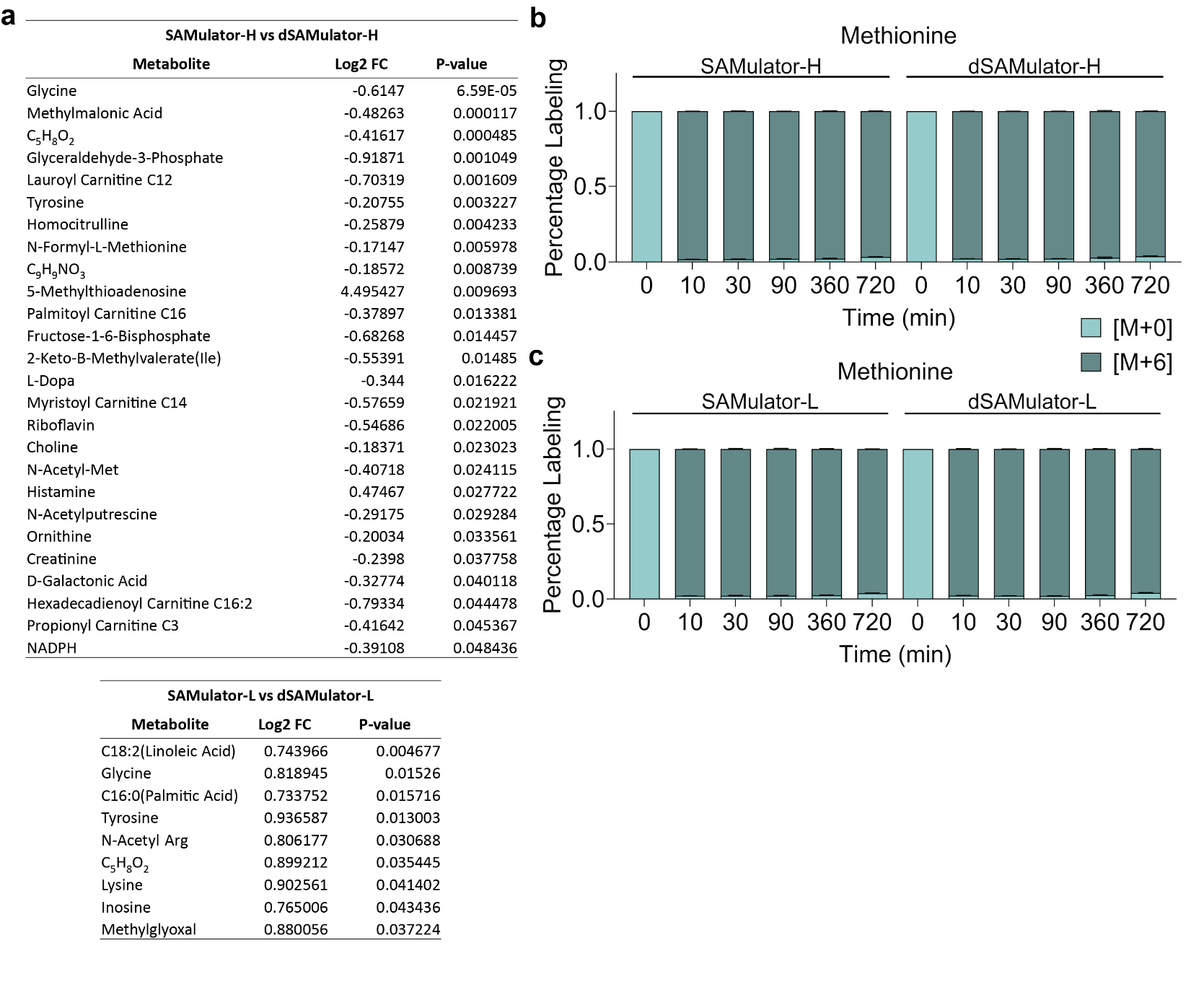

Supplemental Figure 2 Legend

**Supplemental Figure 2. Metabolic changes in response to SAM elevation**

a. Table of additional significantly changed metabolites (P<0.05) in SAMulator-expressing cells relative to their respective dSAMulator control. Corresponding log_2_FC and P-values are listed.

b-c. Incorporation of [^13^C_5_,^15^N]methionine into intracellular methionine pool over time in (b) SAMulator-H and dSAMulator-H and (c) SAMulator-L and dSAMulator-L expressing cells, shown as relative fractions of unlabeled (M+0) and fully labeled (M+6) methionine.

Supplemental Figure 3

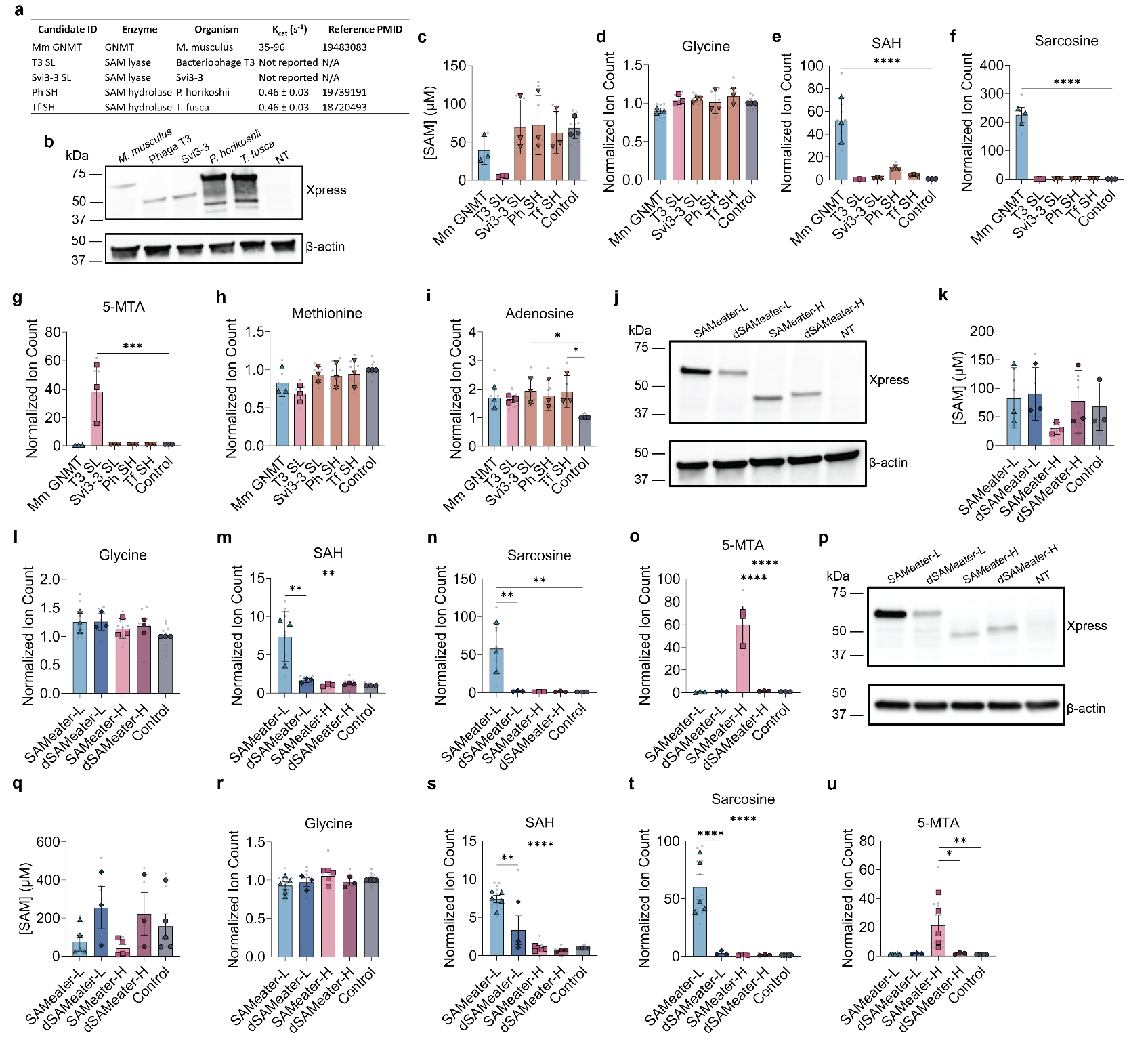

Supplemental Figure 3 Legend

**Supplemental Figure 3. Initial SAMeater screening and validation across multiple cell lines**

a. Table of SAMeater candidates with their respective enzyme, organism, and k_cat_ values.
b. Western blot of Xpress-fused SAMeater candidate expression in HeLa cells, as well as non-transfected (NT) control cells. Representative images from one of three independent experiments.
c. Quantification of SAM levels by LC-MS (n=3 independent experiments with 3 technical replicates).

d-i. Normalized ion count for (c) glycine, (d) SAH, (e) sarcosine, (f) 5-MTA, (g) methionine, and (h) adenosine measured by LC-MS (n=3 independent experiments with 3 technical replicates). Ion counts were normalized to the average ion count of Control. *P<0.05, ***P<0.001, ****P<0.0001; ordinary one-way ANOVA with Tukey’s multiple comparisons test

j. Western blot of Xpress-fused SAMeater expression in Hepa 1-6 cells, as well as non-transfected (NT) control cells. Representative images from one of three independent experiments.
k. Quantification of SAM levels by LC-MS (n=3 independent experiments with 3 technical replicates).

l-o. Normalized ion count for (k) glycine, (l) SAH, (m) sarcosine and (n) 5-MTA measured by LC-MS (n=3 independent experiments with 3 technical replicates). Ion counts were normalized to the average ion count of Control. **P<0.01, ****P<0.0001; ordinary one-way ANOVA with Tukey’s multiple comparisons test.

p. Western blot of Xpress-fused SAMeater expression in 3T3-L1 cells, as well as non-transfected (NT) control cells. Representative images from one of three independent experiments.
q. Quantification of SAM levels by LC-MS (n=3-5 independent experiments with 3 technical replicates).

r-u. Normalized ion count for (q) glycine, (r) SAH, (s) sarcosine and (t) 5-MTA measured by LC-MS (n=3-5 independent experiments with 3 technical replicates). Ion counts were normalized to the average ion count of Control. *P<0.05, **P<0.01, ****P<0.0001; ordinary one-way ANOVA with Tukey’s multiple comparisons test.

For all graphs, technical replicates are shown in small, gray circles, and the average of each independent experiment is shown in a colored symbol. P values > 0.05 are not shown. Control: mClover-mRuby expressing cells.

Supplemental Figure 4

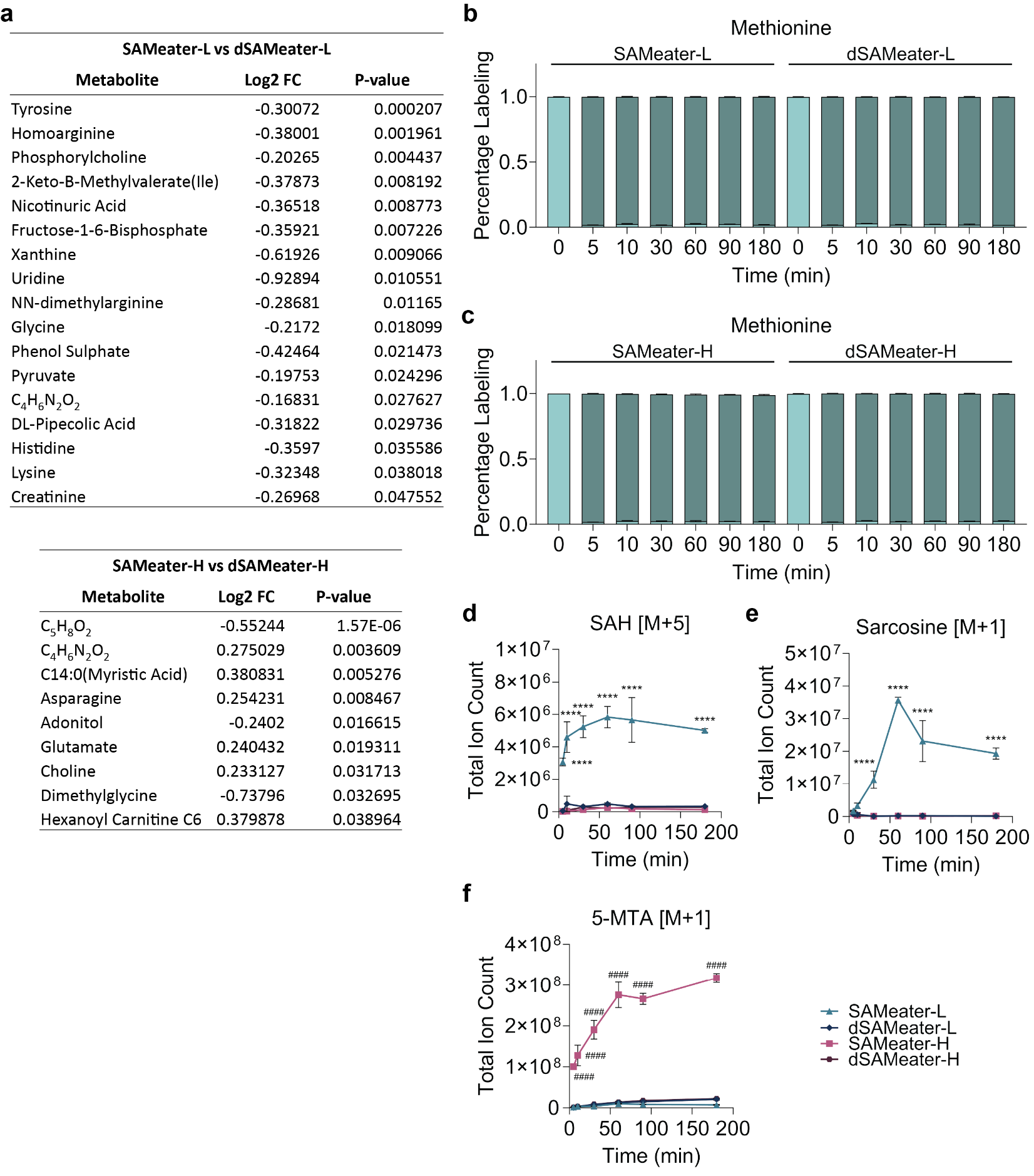

Supplemental Figure 4 Legend

**Supplemental Figure 4. Metabolic changes in response to SAM depletion**

a. Table of additional significantly changed metabolites (P<0.05) in SAMeater-expressing cells relative to their respective dSAMeater control. Corresponding log_2_FC and P-values are listed.

b-c. Incorporation of [^13^C_5_,^15^N]methionine into intracellular methionine pool over time in (b) SAMeater-L and dSAMeater-L and (c) SAMeater-H and dSAMeater-H expressing cells, shown as relative fractions of unlabeled (M+0) and fully labeled (M+6) methionine.

d-f. Total ion count of (d) [M+5] SAH, (e) [M+1] sarcosine, and (f) [M+1] 5-MTA labeling in HeLa cells expressing SAMeaters and dSAMeaters. ****P<0.0001, ^####^P<0.0001; two-way ANOVA with Tukey's multiple comparisons test. Representative data from one of two independent experiments.

Supplemental Figure 5

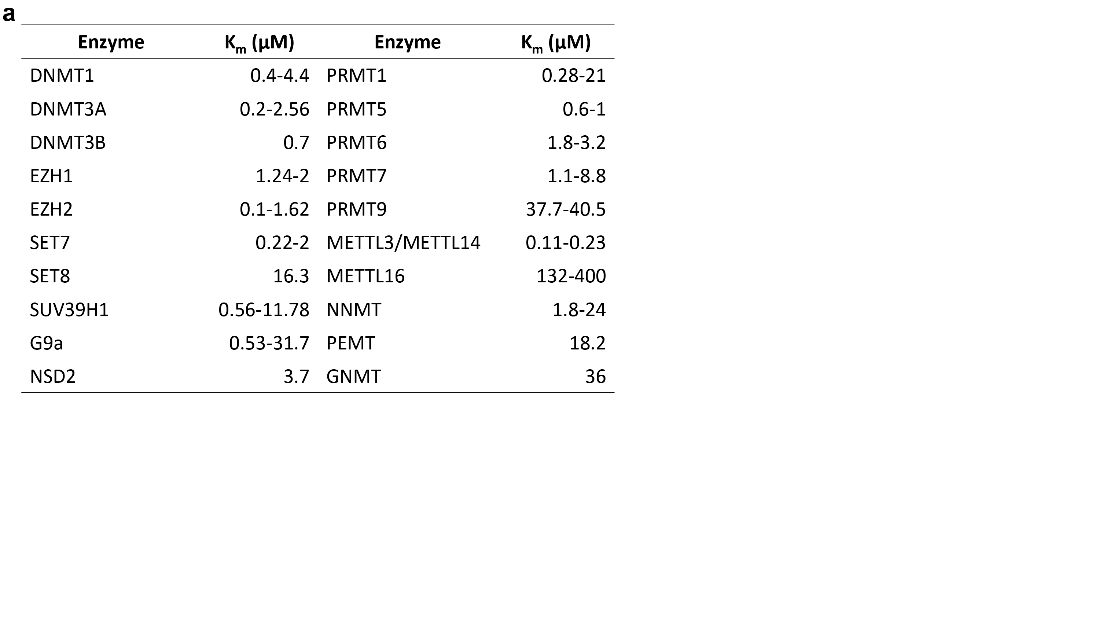

Supplemental Figure 5 Legend

**Supplemental Figure 5. SAM affinity of selected methyltransferases**

a. Reported Michaelis constants (K_m_) for SAM (µM) of selected methyltransferases (MTs).
